# Population Structure, Hybridization, and Repeatable Patterns of Exceptional Hybrid Ancestry Across North American *Alloberberis* Lineages

**DOI:** 10.64898/2026.12.17.774927

**Authors:** Bailey S. Ellis, Alexander S. Zalmat, Avery Mottet, Noland H. Martin

## Abstract

- Understanding how genomic and phenotypic divergence accumulates and persists in the face of gene flow is fundamental to explaining the generation and maintenance of biodiversity. This study examines concordance between genetic and phenotypic variation, the extent and directionality of hybridization, and the relationship between parental divergence and locus-specific ancestry across four nominal species within the recently redefined genus *Alloberberis*.
- Population genomic and morphometric analyses were integrated to evaluate concordance among nominal taxonomy, genetic structure, and phenotypic variation. Chloroplast ancestry and Bayesian genomic cline analyses characterize the directionality of hybridization and locus-specific departures from genome-wide ancestry expectations.
- Genetic and phenotypic variation only partially aligned with nominal taxonomy, revealing previously unrecognized genetic lineages and an intraspecific hybrid zone within *A. trifoliolata*. The two hybrid zones exhibited contrasting hybrid class compositions and asymmetries in cytoplasmic and nuclear ancestry. Highly differentiated parental loci disproportionately exhibited exceptional ancestry in both hybrid zones, and homologous loci exhibited exceptional ancestry in both zones more frequently than expected by chance.
- These findings suggest that genomic divergence accumulated prior to hybridization influences subsequent patterns of locus-specific ancestry and that some genomic consequences of hybridization are evolutionarily repeatable despite distinct demographic, geographic, and evolutionary contexts.

## Introduction

Understanding how genetic and phenotypic divergence accumulates among populations across geographic space and time is fundamental to explaining the origin and maintenance of biodiversity. Divergence arises through the combined action of deterministic (e.g. natural selection) and stochastic processes (e.g. mutation and genetic drift), which together shape genomic variation within and among populations (Coyne & Orr, 2004; Nosil & Feder, 2012). Traditionally, these processes have been viewed as most efficient at driving divergence when populations are geographically isolated, proceeding in the absence of gene flow and culminating in genome-wide differentiation and reproductive isolation (Dobzhansky, 1937; Mayr, 1942; Gavrilets, 2003; Coyne & Orr, 2004, Sobel et al., 2010). More recent empirical and genomic evidence demonstrates that divergence may occur even in the face of ongoing gene flow (Barton et al., 1993; Arnold, 1997; Mallet, 2005; Arnold, 2006; Payseur, 2010, Nadeau et al., 2013; Harrison & Larson, 2016; Zhang et al., 2019). Under these conditions, genomes evolve as heterogeneous mosaics with some regions being permeable to neutral or even adaptive introgression, and others being resistant to introgression because of their roles in local adaptation and or reproductive isolation (Wu, 2001; Nosil et al., 2009; Arnold & Martin. 2009; Payseur, 2010). Such genomic heterogeneity reflects complex interactions among selection, drift, recombination, and demographic histories (Nosil et al., 2009). Determining how these processes manifest across the genome, as well as across geographic space and time, is essential for understanding how lineages persist, diverge, or coalesce (Coyne & Orr, 2004; Mallet,2005; Nosil et al., 2009; Payseur, 2010; Harrison & Larson, 2016).

Taxonomic classifications offer a practical starting point for investigating divergence and testing evolutionary hypotheses. Historically, such classifications have relied primarily on observable morphological characters to delineate taxa, with species descriptions serving as testable hypotheses regarding the partitioning of genetic variation (Nice & Shapiro, 1999; Borba et al., 2002; Lifjeld, 2015). However, when molecular data are utilized to explore these designations, such data often reveal noncongruence with the original taxonomic classifications that were defined by utilizing morphological traits (Nice & Shapiro, 1999; Kool et al., 2012; Dussex et al., 2018; Burbrink et al., 2020; Zalmat et al., 2021 Morard et al., 2024). In some instances, substantial genetic and phenotypic differentiation can arise or persist even in the face of ongoing hybridization and gene flow (e.g. Arnold, 1997; Harrison & Larson, 2016; Sekino et al., 2023, McFarlane et al., 2024), while in other cases genetic divergence may occur among lineages that otherwise remain phenotypically similar (Bruna et al., 1996; Gomez et al., 2002; Chan et al., 2026). As a result, nominal taxonomy may either overestimate or underestimate the number of true distinct evolutionary lineages within a species complex. Integrating high-resolution genomic and morphological data as a means to evaluate species allows for the determination of whether nominal taxonomy corresponds to distinct lineages, uncover cryptic diversity, and accurately map the distribution of biological variation across physical space (Cooper & Uy, 2017; Noguerales et al., 2018; Sotola et al., 2019; Kautt et al., 2020; Opedal et al., 2023).

Morphological similarity may be maintained among genetically distinct lineages through convergent evolution, stabilizing selection, or the retention of ancestral traits (Bickford et al., 2007; Llaurens et al., 2017; Fišer et al., 2018). Conversely, phenotypic differences may arise in response to local selective pressures despite otherwise limited genome-wide differentiation (Arnold, 2006; Schluter, 2009; Nosil & Feder, 2012; Potkamp & Fransen, 2019). Natural hybridization may further complicate these patterns by facilitating the exchange of heterospecific alleles and phenotypes across taxa or, alternatively, by reinforcing prezygotic barriers that limit such exchange (Barton & Hewitt, 1985, Arnold & Hodges 1995; Arnold, 1997; Chan & Levin, 2005). Consequently, comparing patterns of genetic structure, phenotypic variation, and nominal taxonomy provides a foundation for evaluating evolutionary relationships and understanding the processes that generate biological diversity.

Evaluating population genetic structure across a diverse species complex frequently reveals multiple, often previously unrecognized, genetic lineages (Alter et al., 2017; Zalmat et al., 2021; Frade et al., 2025; Guo et al., 2025). Within such complexes, non-admixed individuals can occur either in allopatric isolation or in sympatry with divergent lineages, with or without active hybridization. Non-admixed genotypes provide a baseline of historical divergence and parental reference alleles, while admixed individuals within hybrid zones allow for a detailed examination of present-day reproductive isolation and genetic exchange (e.g. Sung et al., 2018; Sotola et al., 2019; Royer et al.,2020; Fu et al., 2022; Nikolakis et al., 2022; Ribicoff et al., 2025). Broadly defined, hybrid zones are geographic regions where genetically distinct lineages meet, mate, and produce at minimum F_1_ hybrid progeny (Barton & Hewitt, 1985; Harrison, 1990; Barton et al., 1993; Arnold, 1997, Gompert & Buerkle, 2016). Across systems, hybrid zones range from localized sympatric contact zones, where non-admixed parental genotypes co-occur directly with their hybrids (Gompert et al., 2017; Sung et al., 2018; Zalmat et al., 2021), to broad zones of secondary intergradation in which non-admixed populations are separated by substantial geographic distance and potentially bridged by clinal variation across later-generation recombinants (Harrison & Larson, 2016; Gompert et al., 2017). Understanding how evolutionary forces shape different hybrid zones requires distinguishing initial F_1_ hybrid formation (which lacks interspecific genetic recombination) from subsequent backcrossing and inter-hybrid matings that recombine parental genomes (Harrison, 1990; Arnold, 1997; Barton, 2001; Coyne & Orr, 2004; Harrison & Larson, 2016). The rate at which F_1_ hybrids are produced is directly influenced by the strength and nature of reproductive barriers that have evolved between diverged lineages, whereas the extent and direction of later-generation backcrossing determines whether interspecific alleles remain confined to early-generation hybrids or introgress across genomic and geographic space (Mallet, 2005; Arnold et al., 2008; Nosil et al., 2009; Payseur, 2010; Nadeau et al., 2013; Zhang et al., 2019). Notably, both initial F_1_ hybrid formation and subsequent backcrossing are frequently asymmetric, driven by such differences as relative parental abundance, pollinator behavior, flowering phenology, or differential hybrid fitness (Arnold et al., 2010; Keller et al., 2021; Martin et al., 2025). Furthermore, the direction of initial F_1_ hybrid formation is not predictive of any asymmetries that may be observed in subsequent introgression (Martin et al. 2025). Studies that integrate both biparentally inherited nuclear loci with maternally inherited cytoplasmic markers across populations of both non-admixed and admixed individuals make it possible to examine not only the directionality of initial F_1_ hybridization but also the downstream patterns of introgression across taxa.

Beyond documenting hybridization itself, patterns of locus-specific ancestry in hybrid zones can provide insight into the evolutionary processes responsible for both divergence and the continued maintenance of biological diversity. By comparing patterns of ancestry at individual loci to genome-wide expectations, it is possible to identify genomic regions exhibiting either elevated or reduced levels of introgression (Hewitt, 1988; Harrison, 1990; Wu, 2001; Wu & Ting, 2004; Nosil & Schluter, 2011). Loci with alleles that resist introgression may contribute to local adaptation or reproductive isolation, whereas loci that introgress more readily may reflect neutral processes or adaptive advantages in heterospecific genomic backgrounds (Rieseberg & Wendel, 1993; Wu, 2001; Mallet, 2005; Harrison & Larson, 2016). Comparing locus-specific patterns of divergence among non-admixed populations to patterns of introgression observed in hybrid zones therefore provides a means of distinguishing the potential roles of selection, drift, and reproductive isolation in shaping contemporary patterns of variation. Additionally, by comparing locus-specific ancestry across multiple, independent contact zones (e.g. between interspecific and intraspecific hybrid zones) we can evaluate whether evolutionary forces are operating consistently across different spatial and genomic contexts. If consistent signatures of selection are observed across multiple hybrid zones, this provides strong evidence that such loci may contribute to local adaptation, adaptive introgression, or reproductive isolation (Chaturvedi et al. 2020; Westram et al. 2021, Blain et al. 2025). Conversely, non-concordant patterns of selection in hybrid zones may reflect evolutionary processes associated with more localized demographic histories or site-specific environmental selection at a more local scale.

The recently re-defined genus *Alloberberis* (formerly classified within *Mahonia*; Yu & Chung, 2017) comprises six closely related described species that can be found in arid and semi-arid habitats in southern North America (Hickman, 1993; Flora of North America Editorial Committee, 1997). This work focuses on four of those species (*Alloberberis trifoliolata, A. swaseyi, A. haematocarpa*, and *A. fremontii)* which occur in varying degrees of spatial overlap, with notable sympatric localities in central Texas, western Texas, New Mexico and central Arizona (Figure 1). These species were initially described based on several morphological features such as floral, fruiting, and vegetative characteristics including the number of leaflet pairs and leaflet types (Torrey Botanical Club, 1898; Hickman, 1993). However, considerable phenotypic overlap exists among the taxa with pinnately compound leaves, often making species identification difficult in regions where multiple nominal species are reported to occur (Hickman, 1993; Flora of North America Editorial Committee, 1997). This combination of morphological similarity and overlap in geographic distribution makes *Alloberberis* well-suited for investigating the concordance between phenotypic variation and evolutionary relationships among closely related taxa.

**Figure 1:**
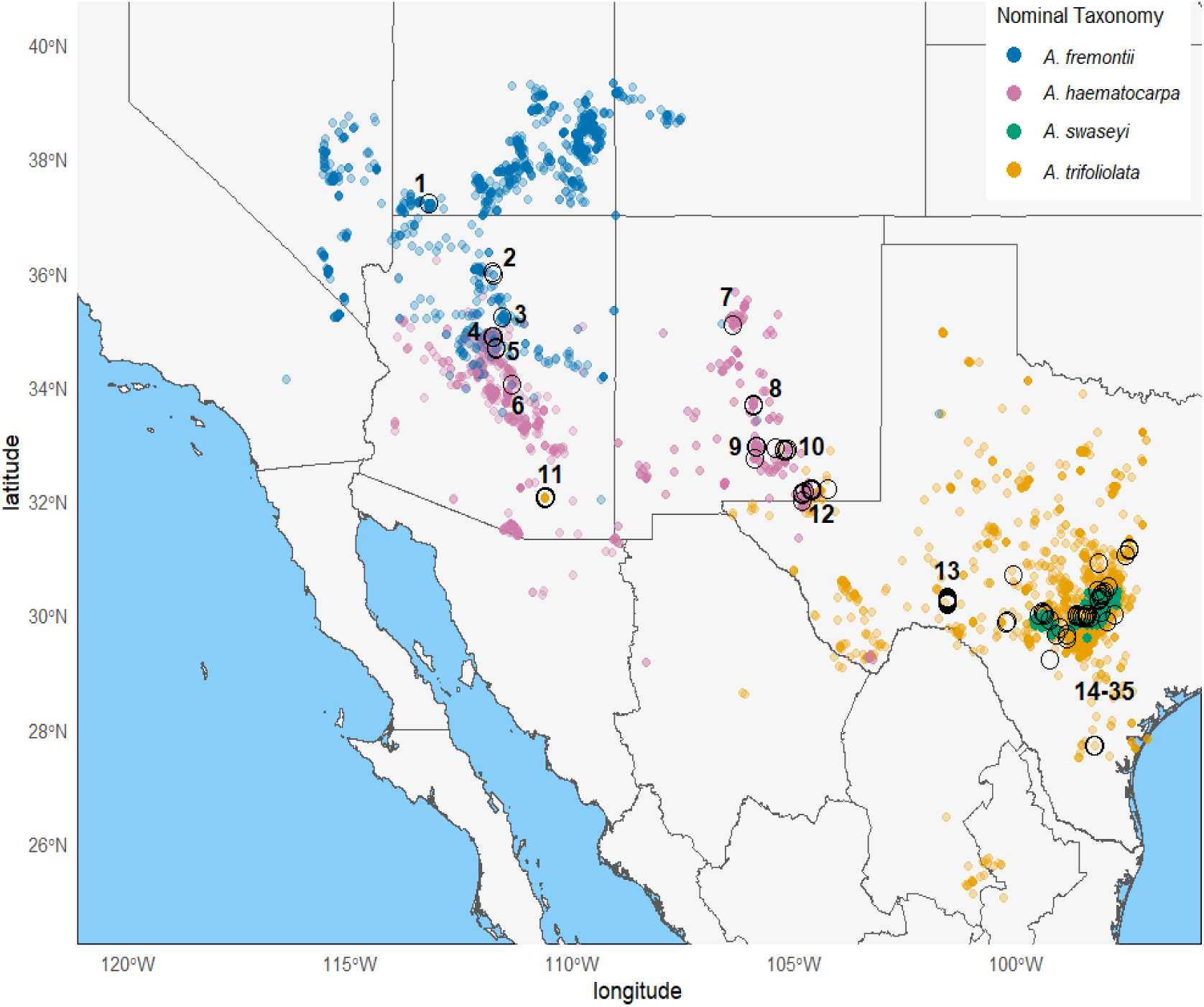
A Map of the known *Alloberberis* collections compiled from publicly available iNaturalist and iDigBio occurrence records. Sampled localities are shown as black circles. Numbers next to each circle correspond to the collection locales referred to in Figure 4 and Table 1. Occurrence records reflect the nominal taxonomy used by iNaturalist and iDigBio users, which provides a taxonomic framework for evaluating population genetic structure.

**Table 1:** Geographic regions, putative taxonomic designations prior to genomic analyses, collection locality numbers (1-35), and sample sizes (n = 667) for all *Alloberberis* genotypes sampled.

| Locality Number | Number of Localities | Region | Putative Taxa | n |
|---|---|---|---|---|
| 1 | 1 | Utah | *A. fremontii* | 30 |
| 2-6,11 | 6 | Arizona | *A. fremontii* | 54 |
|  |  |  | *A. haematocarpa* | 81 |
|  |  |  | *A. trifoliolata* | 30 |
| 7-10 | 4 | New Mexico | *A. haematocarpa* | 94 |
|  |  |  | *A. trifoliolata* | 6 |
| 12-13 | 2 | West Texas | *A. trifoliolata* | 62 |
| 14-35 | 22 | Central Texas | *A. trifoliolata* | 210 |
|  |  |  | *A. swaseyi* | 46 |
|  |  |  | Hybrids | 54 |
| Total | 35 |  |  | 667 |

Previous work has documented natural hybridization between *A. trifoliolata* and *A. swaseyi* in central Texas, indicating that reproductive isolation is incomplete between some described members of the genus (Harms, 2007). Beyond this well-documented hybrid zone, other purported zones of sympatry have been documented between additional species pairs (Figure 1), but whether hybridization is occurring or not has yet to be explored. Furthermore, cryptic contact zones between previously undocumented intraspecific or interspecific *Alloberberis* taxa may provide opportunities to explore the repeatability of evolutionary processes across independent timescales and geographic space. In addition, little is known regarding the broad population genetic structure of *Alloberberis* across its range. In particular, it remains unclear whether currently recognized species in fact correspond to genetically distinct evolutionary lineages or whether morphological similarity has otherwise obscured underlying patterns of genomic divergence. Likewise, although natural hybridization has been documented between *A. trifoliolata* and *A. swaseyi* in central Texas (Harms, 2007), the extent to which admixture occurs elsewhere in the genus and within widely distributed taxa like *A. trifoliolata* remains unknown. Consequently, a range-wide assessment integrating genomic and phenotypic data is needed to critically evaluate current taxonomic hypotheses and characterize patterns of divergence and natural hybridization within this system.

Here we integrate genomic and phenotypic data to characterize population genetic structure, evaluate current taxonomic hypotheses, and assess patterns of hybridization across putative *Alloberberis* taxa in the North American Southwest. Using genome-wide single nucleotide polymorphism (SNP) markers along with quantitative and qualitative morphological characters, we ask: 1) How is genetic and phenotypic variation distributed within and among *Alloberberis* taxa, and to what extent is such variation concordant? 2) What is the extent and directionality of hybridization in these taxa? and 3) Where hybridization occurs, what do patterns of locus-specific ancestry and introgression reveal about the evolutionary processes contributing to divergence, and is there evidence for evolutionary repeatability when comparing hybrid zones across different taxonomic and geographic scales in the *Alloberberis* system?

## Materials and Methods

### Study Species

This study focused on four described *Alloberberis* species occurring from central Texas westward through New Mexico, Arizona and Utah. *Alloberberis trifoliolata* is readily distinguished by its consistently palmately trifoliate leaves, whereas *A. swaseyi*, *A. haematocarpa*, and *A. fremontii* have pinnately compound leaves (Figure 2). Traditionally, these pinnately compound taxa have been differentiated using a combination of phenotypic characters including leaflet number, terminal leaflet length, and terminal leaflet width (Supplemental Figure 1; Hickman 1993). However, substantial overlap in these characters complicates species identification in regions where multiple nominal species reportedly co-occur. Because floral and fruiting structures, which were also utilized during species descriptions, were largely absent during field sampling in the current study, we restricted our phenotypic analyses to leaf morphological characters.

**Figure 2:**
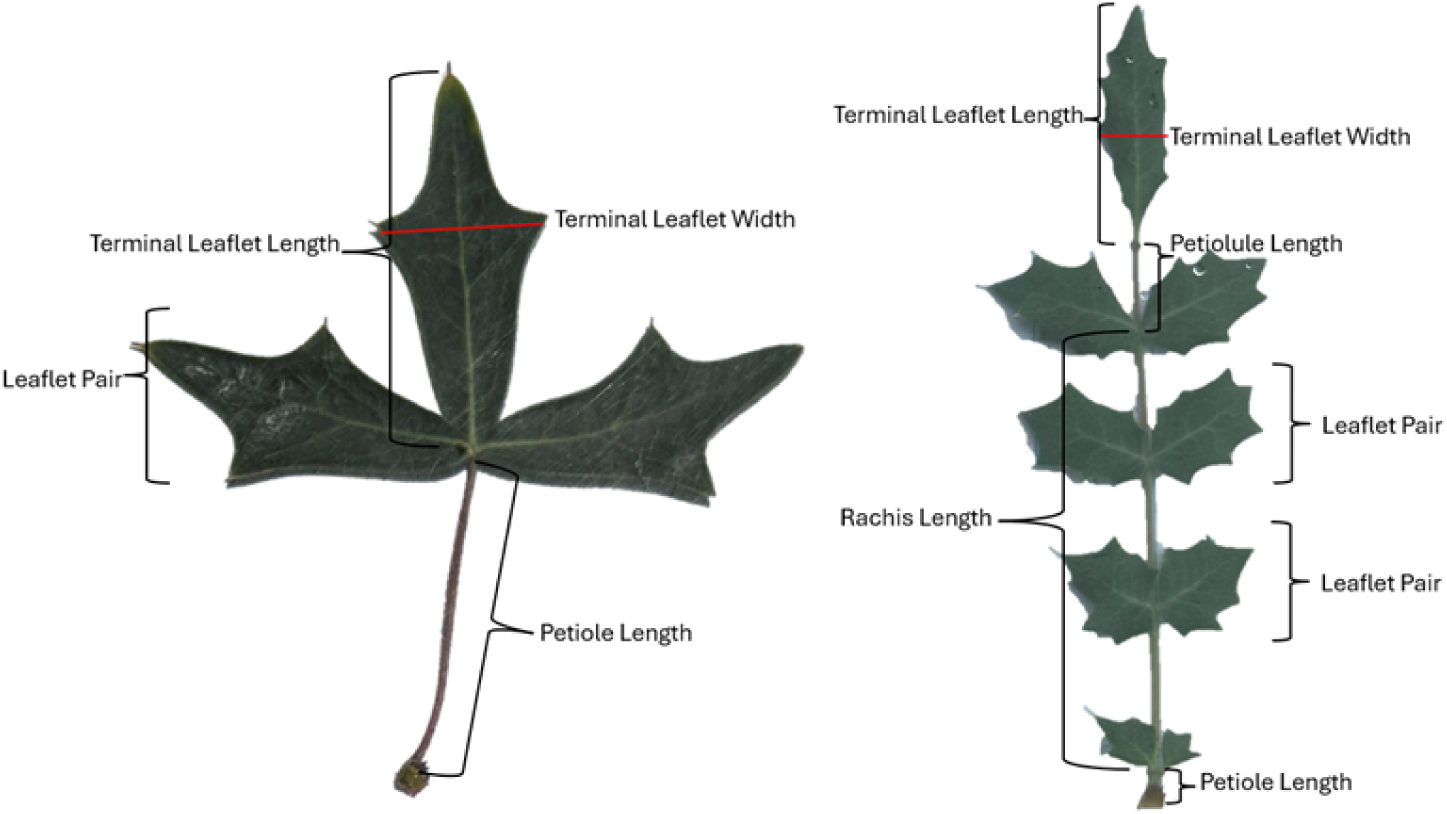
Phenotypic traits measured for both trifoliolate and pinnately compound leaves. Measurements were taken from each individual across three leaves collected from top, middle, and bottom canopy positions

### Field Sampling Methods

We designed our initial sampling to capture putative sympatric and allopatric occurrences across the geographic ranges of the four aforementioned nominal *Alloberberis* species. To identify potential collection locales, we compiled publicly available herbarium records and “research grade” iNaturalist observations (accessed via the *ridigbio* and *rinat* packages in R; iNaturalist in Oct. 2023) to map documented species distributions (Figure 1). Based on these maps, we prioritized three regions of putative sympatry where hybridization and introgression were likely to occur: a central Texas contact zone between *A. trifoliolata* and *A. swaseyi*, a West Texas/New Mexico contact zone between *A. trifoliolata* and *A. haematocarpa*, and a contact zone in central Arizona between *A. haematocarpa* and *A. fremontii* (Figure 1). We also sampled allopatric populations of all putative taxa to provide reference groups for subsequent population genetic analyses.

At each of 35 collection locales, we collected leaf material from 5 to 30 plants for a total of 667 individuals (Table 1). In the contact zones mentioned above we made additional effort to target individuals with intermediate leaf morphologies that might represent hybrids. We tentatively identified plants in the field as one of the four focal taxa or as a putative hybrid based on hypothesized geographic distributions and leaf morphology (Figure 1; Supplemental Figure 1). Because *A. fremontii* and *A. haematocarpa* exhibit substantial morphological overlap, we did not assign tentative field identifications within their putative contact zones (Figure 1). We treated all field identifications strictly as provisional and did not use them to inform downstream genetic or morphometric analyses.

To capture within-individual morphological variation and provide tissue for DNA extraction, we collected three intact leaves from the upper, middle, and lower canopy of each plant (Supplemental Figure 2). Only leaves that were free from obvious herbivory, disease, or other forms of physical damage were selected. Immediately after collection, leaves were placed on a sheet of 0.65-cm grid paper where canopy position and associated metadata were recorded. The leaves were then pressed under clear plexiglass, and a photograph of the sheet was taken and saved. Following photography, the leaves were transferred into labeled coin envelopes and dried in sealed plastic containers containing silica gel packets for subsequent DNA extraction.

### DNA extraction and library preparation

A single leaf-tissue sample was collected from one dried leaf specimen using a standard paper hole punch and placed into an individual tube in a 96-well format with a single tungsten carbide bead. Tissue was ground to a fine powder using a Qiagen TissueLyser, and genomic DNA was extracted using Qiagen DNeasy 96 Plant Kits (Qiagen Inc.) according to the manufacturer’s protocol.

Extracted DNA was then used to prepare a genotyping-by-sequencing (GBS) library following protocols of Meyer & Kircher (2010) and Parchman et al. (2012) with minor modifications (e.g. Sung et al., 2018; Sotola et al., 2019; Zalmat et al., 2021; Nice et al., 2025; Zalmat et al., 2026). Restriction-ligation reactions were performed using EcoRI and MseI restriction enzymes, and Illumina adapters containing unique 8–10 bp barcode sequences were ligated to the resulting fragments. Following restriction-ligation, the resulting products underwent two rounds of PCR amplification using Illumina primers. All PCR products were pooled into a single multiplexed library and submitted to the University of Texas Genomic Sequencing and Analysis Facility (Austin, TX, USA) for size selection using a Pippin Prep quantitative electrophoresis unit (Sage Science, Beverly, MA, USA) and sequencing across two Illumina NovaSeq single-end 100 bp lanes.

### Global Assembly and SNP Filtering

Sequence reads were initially processed by removing all Illumina PhiX control sequences using Bowtie version 1.3.1 (Langmead et al., 2009; Langmead & Salzberg, 2012). Custom Perl scripts were used to parse reads by barcode, assigning sequences to individual samples and removing barcode and adapter sequences. Because no reference genome is available for *Alloberberis*, a *de novo* assembly was generated using a modified dDocent pipeline (Puritz et al., 2014). Reads that were represented in fewer than four individuals or had fewer than four copies per individual were removed prior to assembly. The remaining sequences were clustered using CD-HIT with a minimum sequence similarity of 80% (Li & Godzik, 2006; Fu et al., 2012) to generate a global *de novo* reference assembly. All parsed reads were then aligned to this global assembly using BWA version 0.7.17 allowing for a maximum of four mismatches (Li & Durbin, 2009). SNPs were identified using the *mpileup* and *call* functions implemented in BCFtools version 1.19 (Li, 2011). SNPs were retained if they had an average sequence depth of at least four reads per individual, occurred in at least 80% of individuals, had a minor allele frequency > 0.05, and had a maximum sequence depth of less than two standard deviations above the mean. Only a single randomly chosen SNP was retained from each contig in order to minimize linkage disequilibrium. Genotype likelihoods for each retained SNP were then estimated using a custom Perl script and then utilized for all subsequent population genetic analyses.

### Population Genetic Structure

Population genetic structure was inferred from the global assembly of all collected genotypes using the hierarchical Bayesian clustering program ENTROPY version 2.0 (Gompert et al., 2014b; Shastry et al., 2021). Models with k = 2–10 were evaluated using two independent Markov Chain Monte Carlo (MCMC) chains of 50,000 iterations each, sampling every tenth iteration following a burn-in of 5,000 iterations. Chain convergence was assessed using Gelman–Rubin diagnostic statistics, and effective sample sizes were estimated with the *coda* package in R (Plummer et al., 2024) to evaluate how efficiently the chains explored parameter space. Once chain convergence was confirmed, posterior estimates of genotype probabilities and admixture proportions were averaged across chains to produce the final dataset. The Deviance Information Criterion (DIC) was used to compare model fit across all values of k = 2-10. Rather than seeking to identify a single “best k,” we report on all informative clustering solutions in order to capture hierarchical population structure, making note of models that produced ancestry patterns lacking clear biological interpretation or exhibited substantial increases in DIC relative to other models. Principal components analysis (PCA) of posterior genotype probabilities estimated by ENTROPY was used to initially visualize genetic clustering among individuals.

### Population Divergence

Pairwise Nei’s G_ST_ (Nei, 1987) was calculated among the genetic clusters identified in the global assembly ENTROPY model to quantify genome-wide differentiation between populations. Population assignments were based on global ENTROPY ancestry as estimated in the k = 7 model. Populations that were confirmed to be hybrid based on comparisons between interclass heterozygosity and genome-wide ancestry (described below) were excluded from analyses of population divergence to avoid confounding estimates of differentiation among non-hybrid populations with patterns generated by recent hybridization. Posterior genotype probabilities estimated from the same global ENTROPY model used for population assignment were used to estimate allele frequencies for each population, and multilocus G_ST_ values were calculated among all population pairs following Nei (1987) in R (R Core Team, 2025).

### Phenotypic Analyses□□□

Leaf morphometric traits were selected based on characters used in previous taxonomic treatments of *Alloberberis* (Hickman, 1993; Harms, 2007). Morphological data were extracted from digital images using TPSDig2 (Rohlf, 2006). For each individual, measurements were obtained from a separate leaf of the upper, middle, and lower portions of the canopy. Five quantitative traits (terminal leaflet length, terminal leaflet width, rachis length, petiolule length, and petiole length) and three discrete traits (leaflet pair number, terminal leaflet spine count, and first leaflet pair spine count) were recorded for each leaf (Figure 2). Multivariate phenotypic variation among genetically inferred lineages was then evaluated using distance-based redundancy analysis (dbRDA) implemented in the *vegan* package in R (Oksanen et al., 2007). Measurements from each canopy position were retained as separate morphological variables for each individual in the dbRDA. Populations that were confirmed to be hybrid based on comparisons between interclass heterozygosity and genome-wide ancestry (described below) were excluded so that phenotypic differences among species could be evaluated without the influence of intermediate or transgressive hybrid morphologies. Continuous variables were log-transformed prior to analysis to reduce the influence of larger measurements and emphasize proportional differences, and Gower (1971) distances were calculated from the combined set of continuous and discrete morphological traits. Genetic lineage assignments inferred from the global k = 4 ENTROPY model were used as the explanatory variable. Significance was assessed by using a permutation-based ANOVA with 9,999 permutations.

### Hybridization Across Alloberberis

We identified two zones of admixture in the global ENTROPY model. To determine whether these patterns reflected contemporary hybridization or historical introgression or incomplete lineage sorting, two separate *de novo* assemblies were generated using only individuals collected from the central Texas *A. trifoliolata* × *A. swaseyi* and Arizona *A. trifoliolata* × central Texas *A. trifoliolata* hybrid zones, respectively, to capture locally relevant genetic variation. These assemblies were generated and filtered following the same procedures described above for the global assembly. Population structure was evaluated using ENTROPY with the same MCMC settings and convergence diagnostics described above. Posterior estimates of genome-wide ancestry (*q*) from the respective k = 2 models were used to identify parental (*q* ≥ 0.99 or *q* ≤ 0.01) and admixed (0.01 < *q* < 0.99) individuals independent of field identifications.

For admixed individuals, genome-wide ancestry (*q*) was compared with interclass heterozygosity (*Q*) to determine whether patterns of ancestry were consistent with recent hybridization and to characterize hybrid class (i.e. F_1_, F_2_, late filials, backcrosses, etc.).

Because chloroplast genomes are maternally inherited in Berberidaceae (Zhang et al., 2003), we utilized chloroplast DNA to determine the directionality of hybrid formation and evaluate patterns of asymmetric cytoplasmic introgression in both hybrid zones. Sequence reads from all individuals included in each hybrid-zone assembly were aligned to a published *A. trifoliolata* chloroplast genome (NCBI accession MT335780; Hsieh et al., 2022) using BWA with the same alignment parameters described in above assemblies. Sequence variants were identified using the *mpileup* and *call* algorithms implemented in BCFtools under a haploid model (Li, 2011). Parental-lineage-diagnostic chloroplast SNPs were identified separately for each hybrid zone as those exhibiting nearly fixed differences in allele frequencies (Δp ≥ 0.98) between the two parental groups. For each hybrid identified in ENTROPY, haploid allele calls (coded as 0 or 1) were compared with the corresponding allele frequencies of both parental groups at each diagnostic SNP. The absolute differences were then averaged across loci for each parental group, and maternal ancestry was assigned to the lineage exhibiting the smaller mean difference. These assignments were subsequently compared with genome-wide ancestry estimates (*q*) to assess the directionality of hybrid formation and patterns of cytoplasmic inheritance among later-generation hybrids.

### Bayesian Genomic Clines Analysis

Bayesian genomic cline analyses were conducted using BGC version 1.03 (Gompert & Buerkle, 2011; Gompert et al., 2012) to identify loci exhibiting ancestry patterns that departed from genome-wide expectations across both hybrid zones. Because F_1_ hybrids have not undergone recombination between parental genomes and therefore provide limited information about locus-specific patterns of ancestry following recombination, individuals classified as F_1_ hybrids were excluded from these analyses. For each locus, BGC estimates two genomic cline parameters, *α* and *β*. The *α* parameter describes shifts in locus-specific ancestry relative to genome-wide ancestry, whereas *β* describes the rate of transition between parental ancestries across the genomic background. Loci with 95% credible intervals (CI) for *α* or *β* that excluded zero were considered to exhibit significant departures from genome-wide ancestry expectations.

For the central Texas *A. trifoliolata* × *A. swaseyi* hybrid zone, 120 non-admixed *A. trifoliolata* individuals (*q* ≥ 0.99), 46 non-admixed *A. swaseyi* individuals (*q* ≤ 0.01), and 13 recombinant hybrids (0.01 < *q* < 0.99) were included. Firstly, SNP count files containing allele counts for each individual at each locus were generated. Then the BGC model was initiated with four independent MCMC chains of 50,000 iterations, sampling every tenth iteration following a burn-in of 10,000 iterations. Convergence was assessed using Gelman–Rubin diagnostic statistics and effective sample sizes estimated with the *coda* package in R. The analysis of the intraspecific *A. trifoliolata* hybrid zone included 67 recombinant hybrid individuals, 22 non-admixed parental individuals from Arizona (*q* ≤ 0.01), and 131 non-admixed parental individuals from central Texas (*q* ≥ 0.99). A separate BGC model was initiated for this hybrid zone using four independent MCMC chains of 500,000 iterations sampling every tenth iteration following a burn-in of 50,000 iterations. Chain convergence and model performance were assessed using the same procedures described above.

### Associations Between Locus-specific Differentiation (Gst) and Locus-specific Ancestry Deviations (*α* and/or *β*)

Locus-specific Nei’s G_ST_ was calculated for samples that comprised non-admixed individuals from the central Texas *A. trifoliolata × A. swaseyi* hybrid zone, and separately for those that comprised the *A. trifoliolata* intraspecific hybrid zone. Individuals were assigned as non-admixed as described in the above hybrid zone analyses. Loci found to be within the upper 1% of the locus-specific G_ST_ distributions were categorized as highly differentiated.

To test the a priori hypothesis that loci exhibiting exceptional differentiation disproportionately overlap with those exhibiting exceptional deviations in ancestry proportions, we used 2 × 2 contingency tables to perform one-tailed Fisher’s exact tests separately for each hybrid zone. Each locus was characterized based on whether it was highly differentiated (with respect to locus-specific measures of G_ST_) and whether it exhibited exceptional departures from genome-wide ancestry expectations (CI ≠ 0) with respect to the *α* and/or *β* BGC parameters).

### Repeatability of Exceptional Loci Across Hybrid Zones

To determine whether homologous loci exhibited repeated departures from genome-wide patterns of ancestry across both hybrid zones, we compared loci with exceptional BGC parameter estimates (*α* and/or *β*) across the two separate hybrid-zone assemblies. Because independent *de novo* assemblies were used to analyze each hybrid zone, both assemblies were reciprocally aligned using BWA (Li & Durbin, 2009) to identify only those loci shared across both hybrid zones.

To specifically test whether loci identified as exceptional in both hybrid zones co-occurred more frequently than expected by chance, we used a 2 × 2 contingency table to perform a chi-square test. Each locus shared across both hybrid zones was characterized based on whether it revealed exceptional deviations in ancestry (*α* and/or *β*) in the central Texas *A. trifoliolata × A. swaseyi* hybrid zone (CI ≠ 0), and in the *A. trifoliolata* intraspecific hybrid zone (CI ≠ 0).

## Results

### Collections and Assemblages

Our sampling effort spanned the ranges of the four targeted taxa and resulted in the collection of 667 individuals. Following filtering, the global population-genomic assembly contained 33,506 SNPs across 632 individuals. The central Texas *A. trifoliolata* × *A. swaseyi* hybrid-zone assembly contained 33,340 SNPs across 220 individuals, including 166 parental and 54 hybrid individuals. Alignment of sequencing reads from these individuals to the *A. trifoliolata* chloroplast reference genome yielded 132 chloroplast SNPs. The assembly generated to characterize the newly identified hybrid zone within nominal *A. trifoliolata* contained 37,992 SNPs across 220 individuals, including 153 parental and 67 hybrid individuals, while alignment of these individuals to the same chloroplast reference genome yielded 94 chloroplast SNPs. Morphological analyses were conducted using measurements from 317 individuals.

### Population Genetic Structure

PCA of posterior genotype probabilities estimated by ENTROPY revealed that the first two principal components explained 83.0% of the total genotypic variation among individuals. PC1 alone accounted for 76.8% of the variation and clearly separated *A. trifoliolata* from the pinnately compound taxa (Figure 3). Individuals from the central Texas *A. trifoliolata* × *A. swaseyi* hybrid zone showed genetic intermediacy along PC1 between the parental groups, whereas *A. trifoliolata* individuals collected from Arizona were not distinguishable from other *A. trifoliolata* along this axis. PC2 accounted for an additional 6.2% of the genotypic variation and primarily differentiated the pinnately compound taxa. Individuals identified as *A. haematocarpa* from Arizona occupied the lower end of PC2 and were differentiated from the other pinnately compound groups, while individuals identified as *A. fremontii* from Arizona and *A. haematocarpa* from New Mexico occupied an overlapping intermediate position clustering close together along this axis. *A. swaseyi* individuals clustered toward the upper end of PC2 forming a distinct cluster (Figure 3).

**Figure 3:**
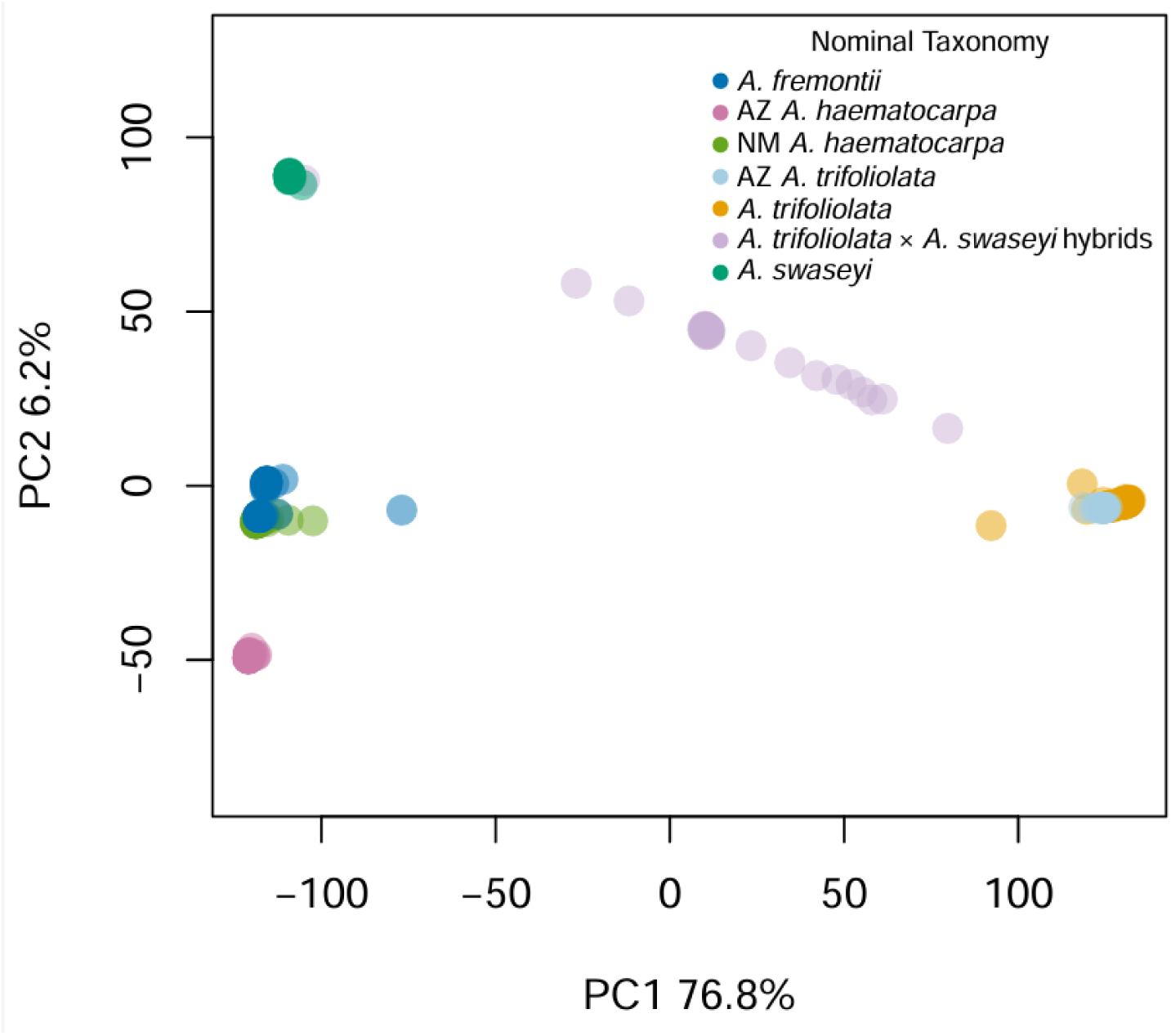
Ordination of the first two principal components (PC1 and PC2) derived from posterior genotype probabilities estimated in the k = 7 ENTROPY model from the global *Alloberberis* dataset. Each point represents an individual plant colored according to its purported taxonomic species designation.

In the global ENTROPY analysis, DIC decreased substantially from k = 2 through k = 4, with k = 4 yielding the lowest DIC value, and increased across subsequent models from k = 5 through k = 7 (Supplemental Figure 3; Supplemental Table 4). Although k = 4 provided the best-supported model according to DIC, additional biologically interpretable population structure emerged at higher values of k; therefore, models through k = 7 were also considered. Models at k ≥ 8 were not included as they showed poor chain convergence and low effective sample sizes and failed to reveal additional biologically interpretable structure.

At k = 2, individuals with trifoliate leaf morphology, nominally identified as *A. trifoliolata*, were separated from all pinnately compound taxa (Figure 4). Individuals from the central Texas *A. trifoliolata* × *A. swaseyi* hybrid zone exhibited intermediate ancestry between these two groups, with many individuals receiving approximately equal contributions from each ancestry component. At k = 3, *A. swaseyi* was resolved as a distinct genetic cluster, while individuals from the central Texas hybrid zone retained mixed ancestry between the *A. trifoliolata* and *A. swaseyi* clusters. At k = 4, populations 4–6 from central Arizona, previously identified as a potential contact zone between *A. fremontii* and *A. haematocarpa*, were resolved as a distinct genetic group with little evidence of admixture. In contrast, individuals identified as *A. fremontii* from Arizona and Utah remained indistinguishable from individuals identified as *A. haematocarpa* from New Mexico. The k = 5 model did not resolve any additional geographically or taxonomically distinct groups but instead introduced a third ancestry component at relatively even proportions among individuals in the central Texas hybrid zone. At k = 6, individuals identified as *A. haematocarpa* from New Mexico were distinguished from *A. fremontii* populations in Arizona and Utah (Figure 4). Finally, at k = 7, a distinct ancestry component was resolved among *A. trifoliolata* individuals from Arizona, while populations in West Texas exhibited intermediate ancestry between the Arizona and central Texas *A. trifoliolata* groups across a broad range of ancestry proportions. The k = 8 model resolved no additional biologically interpretable genetic structure.

**Figure 4:**
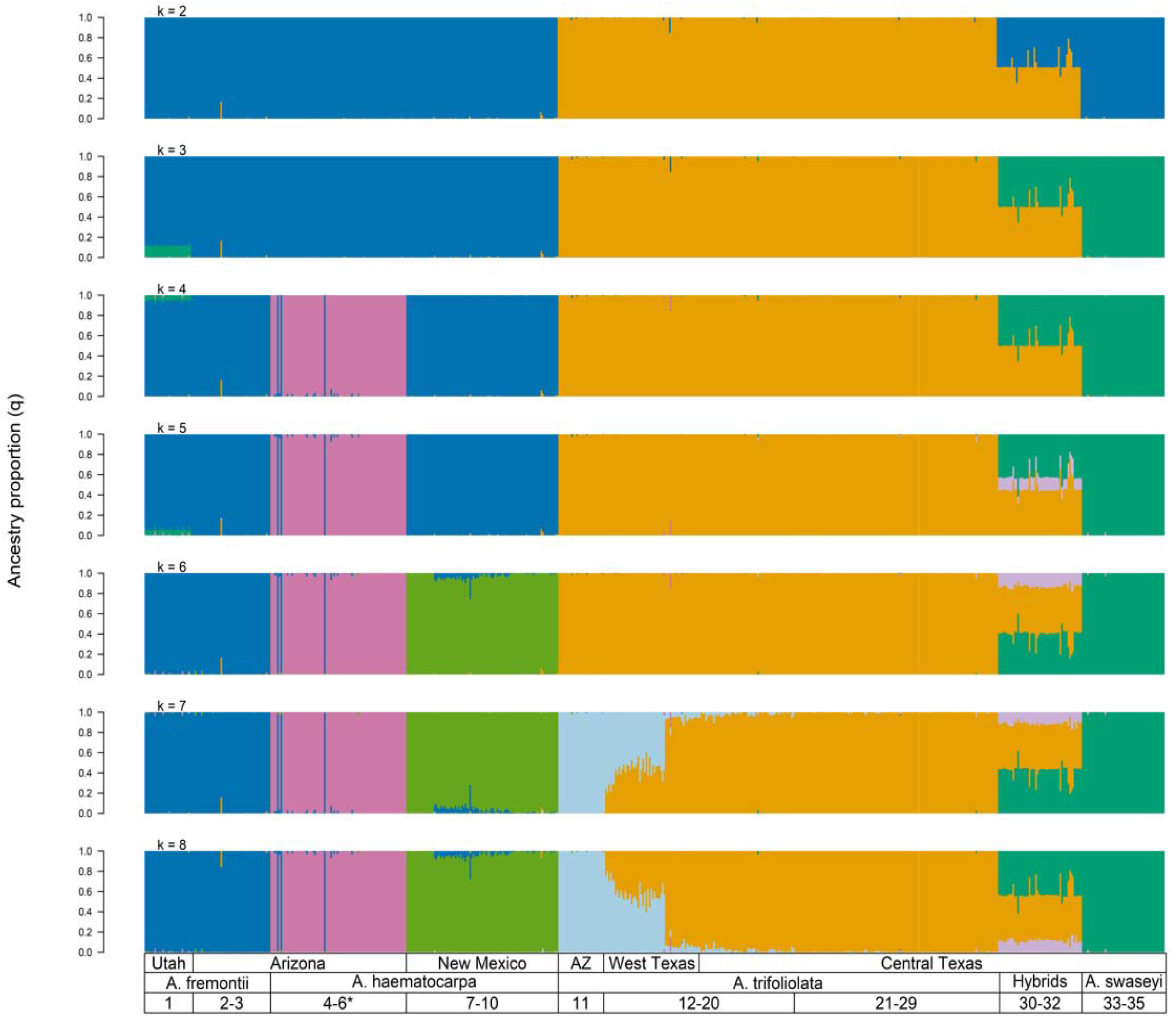
Estimates from ENTROPY of genome-wide ancestry (*q*) among 632 individuals across 33,506 SNPs. Each vertical bar represents an individual genotype, with colored segments indicating the posterior ancestry proportion assigned to each genetic cluster. Individuals are ordered along the X axis by geographic regions, provisional taxonomic designations, and collection locality numbers (1-35). The “*” denotes central Arizona localities (4-6) initially targeted as putative zones of geographic overlap between *A. fremontii* and *A. haematocarpa*.

### Population Divergence

Pairwise G_ST_ estimates among genetically inferred lineages revealed patterns of differentiation consistent with the ENTROPY clustering and PCA analyses (Figure 5). The greatest differentiation occurred between *A. trifoliolata* and the pinnately compound lineages, with G_ST_ values ranging from 0.671 between central Texas *A. trifoliolata* and *A. fremontii* to 0.732 between Arizona *A. trifoliolata* and *A. swaseyi*. In contrast, the two geographically differentiated *A. trifoliolata* lineages showed substantially lower differentiation from one another (G_ST_ = 0.103). Among the pinnately compound lineages, *A. fremontii* and New Mexico *A. haematocarpa* exhibited the lowest pairwise differentiation (G_ST_ = 0.067), consistent with their close clustering in the PCA and lower-k ENTROPY models. Arizona *A. haematocarpa* showed greater differentiation from both New Mexico *A. haematocarpa* (G_ST_ = 0.171) and *A. fremontii* (G_ST_ = 0.175), while *A. swaseyi* was more strongly differentiated from the western pinnately compound groups, with G_ST_ values ranging from 0.218 to 0.305 (Figure 5).

**Figure 5:**
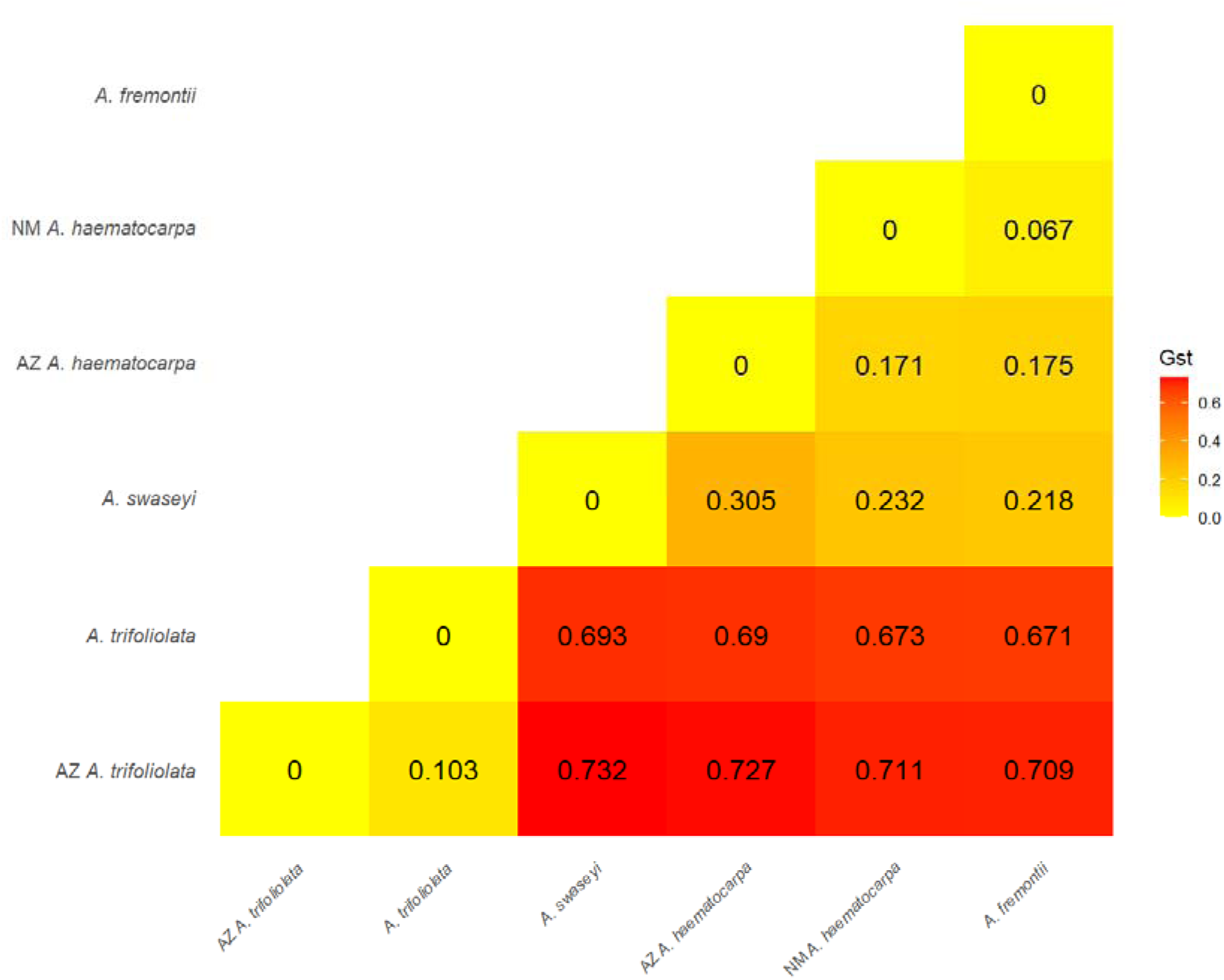
Genetic differentiation among the six groups of non-admixed individuals corresponding to the genetic lineages inferred from the global ENTROPY model at k = 7. Numbers within cells report Nei’s G_ST_ estimates, and colors correspond to the magnitude of genetic divergence (yellow = low, red = high). Group labels denote geographic origin and putative nominal taxonomy (which does not strictly align with genetic assignments).

### Phenotypic Variation

Phenotypic variation did not fully correspond with initial nominal taxonomy but was generally consistent with the genetic structure identified in the genetic analyses. Genetic grouping accounted for 40.64% of the total phenotypic variation and was significant in the dbRDA (*P* < 0.001). The first constrained axis accounted for 34.9% of the total variation and primarily separated *A. trifoliolata* from the pinnately compound groups. Among the pinnately compound groups, *A. fremontii* from Arizona and Utah and *A. haematocarpa* from New Mexico clustered closely in morphospace, whereas Arizona *A. haematocarpa* showed partial separation from this group. The second constrained axis explained 3.9% of the variation and primarily differentiated *A. swaseyi* from the western pinnately compound groups (Figure 6). Overall, multivariate phenotypic variation was more concordant with genetically inferred lineages than with nominal taxonomic assignments, although substantial phenotypic overlap remained among the pinnately compound groups.

**Figure 6:**
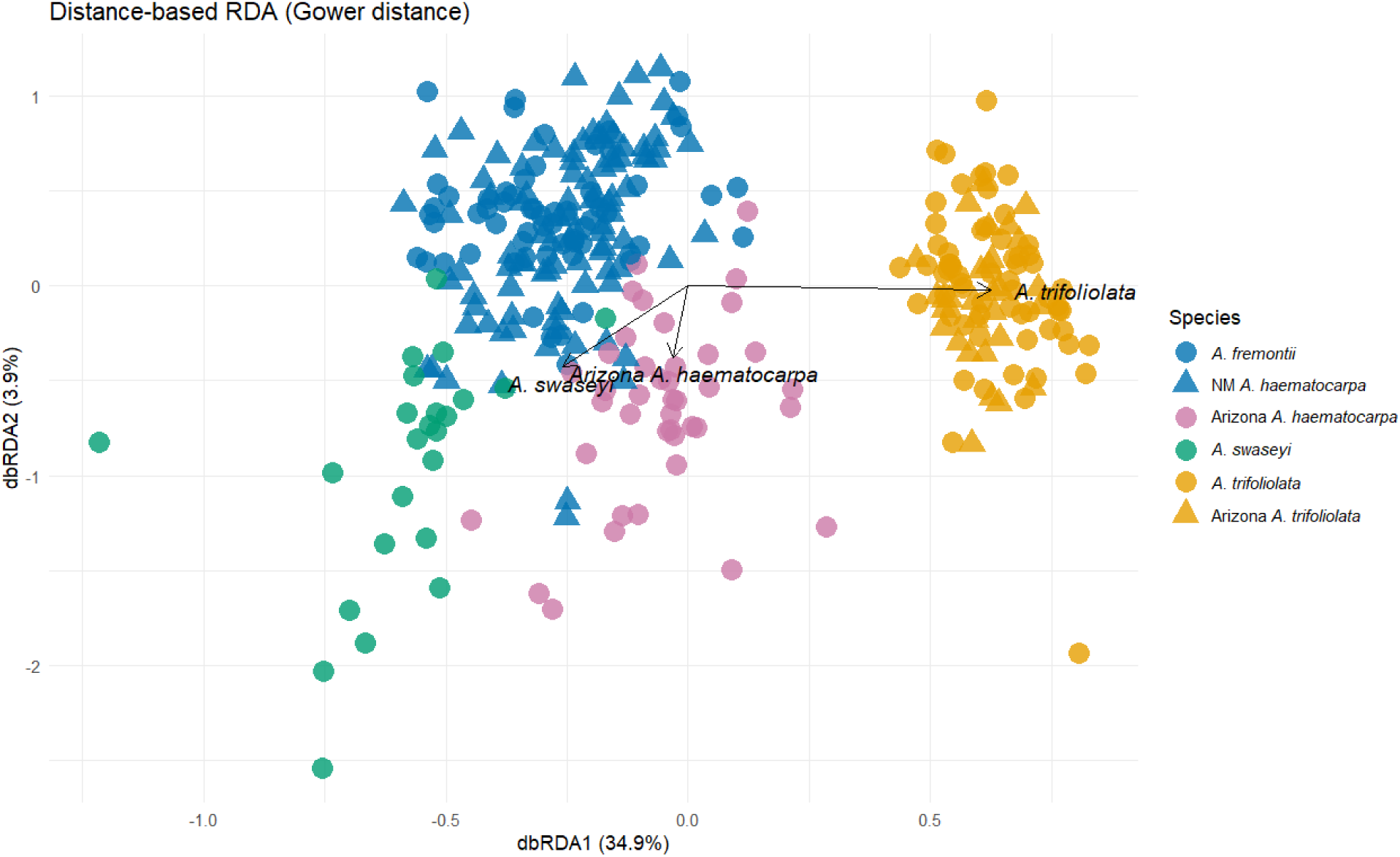
Ordination of the first two constrained axes (dbRDA1 and dbRDA2) from distance-based redundancy analysis (dbRDA) of leaf morphological variation among 317 non-admixed *Alloberberis* individuals. The four genetic groups inferred from the global ENTROPY analysis (*k* = 4) were used as predictor variables. Arrows indicate the direction and relative strength of associations between genetic-group predictors and the ordination axes. Each point represents an individual plant, colored according to its genetic assignment at *k* = 4. Point shapes distinguish the geographic groups corresponding to genetic structure resolved at *k* = 7.

### Hybridization and Hybrid Zone Structure

Comparison of genome-wide ancestry (*q*) and interclass heterozygosity (*Q*) confirmed contemporary hybridization between *A. trifoliolata* and *A. swaseyi* in central Texas (Figure 7A). Of the 54 admixed individuals identified in this contact zone, 41 were classified as F_1_ hybrids, while 13 were classified as late-generation backcrosses (Figure 7A). Backcrossing was strongly asymmetric, with 11 individuals backcrossed towards *A. trifoliolata*, and only two toward *A. swaseyi*, (two-sided exact binomial test, *P* = 0.0225).

**Figure 7:**
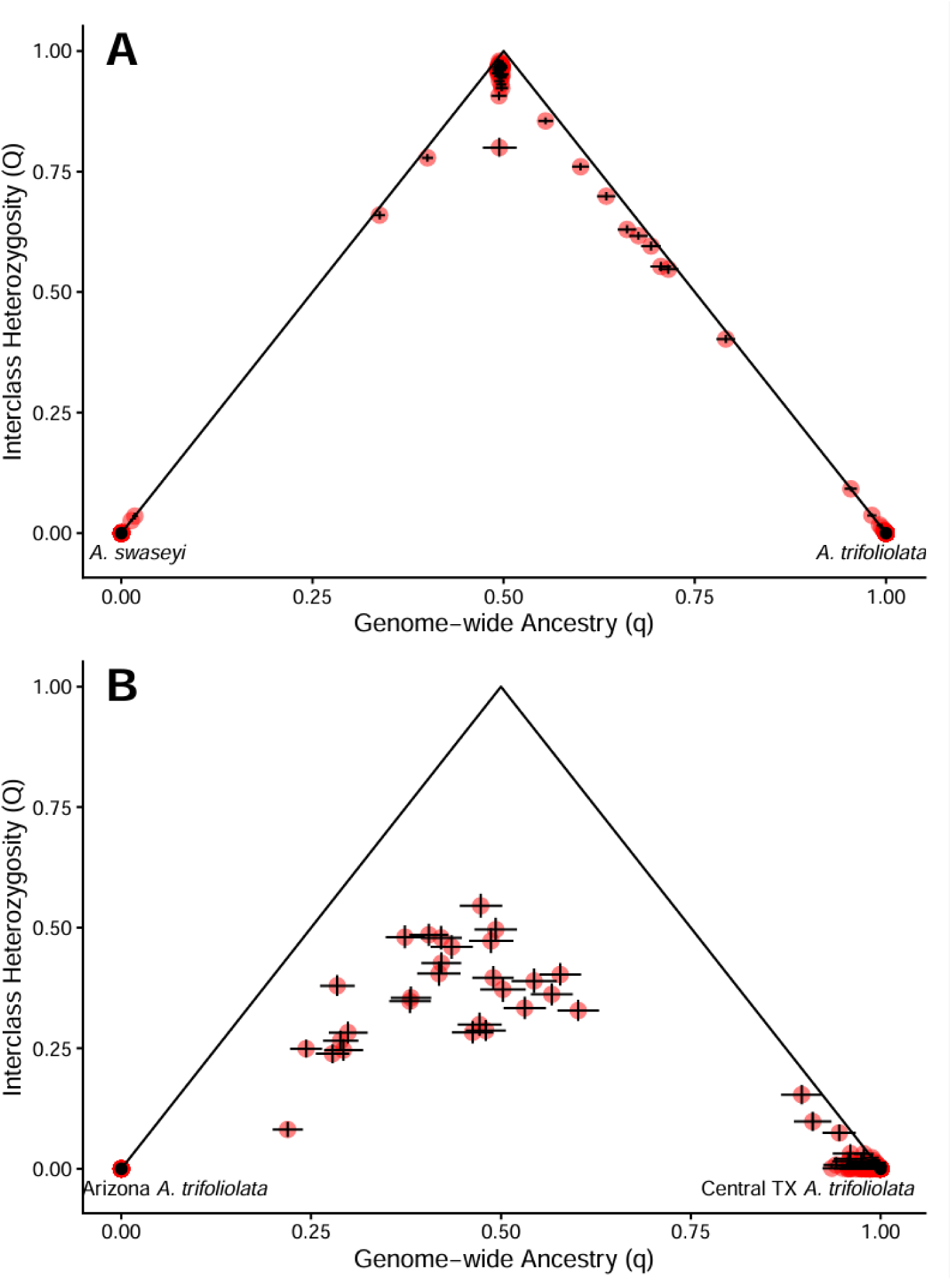
Plotted here are interclass heterozygosity (*Q*) estimates as a function of genome-wide ancestry (*q*) inferred from k = 2 ENTROPY models for **(A)** central Texas *A. swaseyi* (n = 46), central Texas *A. trifoliolata* (n = 120), and their hybrids (n = 54) and **(B)** Arizona *A. trifoliolata* (n = 22), central Texas *A. trifoliolata* (n=131), and admixed individuals (n = 67). Each point represents an individual, with horizontal bars indicating the 95% credible intervals for genome-wide ancestry estimates (*q*).

Chloroplast ancestry also exhibited a strong asymmetry in the central Texas contact zone, with 46 of the 54 hybrids (85.2%) carrying *A. swaseyi* chloroplast (two-sided exact binomial test, *P* < 0.0001). Among the 41 F_1_ hybrids, 35 (85.4%) had *A. swaseyi* maternal ancestry compared to only 6 (14.6%) with *A. trifoliolata* maternal ancestry (two-sided binomial test: *P* < 0.0001).

This maternal bias persisted among the backcrosses as well, with both individuals backcrossed towards *A. swaseyi* carrying *A. swaseyi* chloroplasts. In the backcrossed hybrids towards *A. trifoliolata*, 9 of the 11 (81.8%) individuals backcrossed towards *A. trifoliolata* had *A. swaseyi* plastids while the remaining 2 (18.2%) revealed *A. trifoliolata* maternal ancestry (two-sided binomial test: *P* = 0.0654).

Joint estimates of genome-wide ancestry (*q*) and interclass heterozygosity (*Q*) also confirmed admixture between the Arizona and central Texas lineages of *A. trifoliolata* (n = 67, Figure 7B). Unlike the central Texas *A. trifoliolata* × *A. swaseyi* contact zone, no non-admixed parental genotypes or distinct F_1_ hybrids were detected within this geographically broad contact zone (Figures 4 and 7b). Instead, admixed individuals exhibited a wide range of *q* : *Q* values indicative of late generation hybridization. Cytoplasmic inheritance across this broad contact zone was also unidirectional, with the 67 admixed individuals having chloroplast haplotypes derived exclusively from the Arizona parental lineage (two-sided exact binomial test, *P* < 0.0001).

### Genomic Clines and Locus-specific Divergence

Genomic cline analysis of the central Texas *A. trifoliolata* × *A. swaseyi* hybrid zone identified locus-specific deviations in ancestry. Estimates of *α* ranged from −0.799 to 0.838 in this hybrid zone, with a total of 139 loci (0.417%) revealing significant positive *α* estimates, indicating excess *A. trifoliolata* ancestry, and 149 loci (0.447%) revealing significantly negative *α* estimates indicating excess *A. swaseyi* ancestry. The number of positive and negative *α* outliers did not differ significantly (binomial test, P = 0.596) in this hybrid zone, and no loci revealed significant *β* estimates.

The *A. trifoliolata* intraspecific hybrid zone showed substantially greater heterogeneity in genomic cline parameters with estimates of *α* ranging from −3.127 to 3.823 and *β* estimates ranging from −12.471 to 17.308. A total of 4,930 loci (12.97%) had significantly positive *α* estimates, indicating excess ancestry from the central Texas lineage. This was roughly twice the number of loci that revealed negative *α* estimates (n = 2,424, 6.38%) with excess ancestry from the Arizona lineage, and this was a significant difference (binomial test, P < 0.001). There were 3,042 loci (8.01%) that had significantly positive *β* estimates and 2,177 loci (5.73%) that had significantly negative *β* estimates.

Locus-specific G_ST_ analyses identified the 335 most differentiated (upper 1%) loci in the central Texas *A. trifoliolata* × *A. swaseyi* hybrid zone and the 380 most differentiated (upper 1%) loci in the *A. trifoliolata* conspecific hybrid zone. These highly differentiated loci were found to disproportionately overlap with loci exhibiting exceptional patterns of genomic cline ancestry. In the central Texas hybrid zone, loci in the upper 1% of the G_ST_ distribution were significantly more likely to also be the same loci with genomic cline parameter estimates (Fisher’s exact test, *P* = 0.027). Specifically, 7 loci (2.4X more than expected) were found to be both highly differentiated and exceptional BGC outliers. 328 loci were highly differentiated but not exceptional BGC outliers, 281 were not highly differentiated but BGC outliers, and 32,724 were neither.

Similarly, in the *A. trifoliolata* conspecific hybrid zone, highly differentiated loci also overlapped with exceptional BGC loci more often than expected by chance (Fisher’s Exact Test, *P* = 0.037). In this hybrid zone, 119 loci were both highly differentiated and exceptional BGC outliers (1.15X more than expected), 261 were highly differentiated but not exceptional BGC outliers, 10,179 were not highly differentiated but exceptional BGC outliers, and 27,433 were neither.

### Concordance of Exceptional Ancestry Across Independent Hybrid Zones

Reciprocal alignment of the two hybrid-zone assemblies identified 3,239 homologous loci that were shared across both hybrid zones. Loci exhibiting exceptional deviations in genomic ancestry (whether *α* and/or *β*) co-occurred across both hybrid zones more frequently than expected by chance (Chi-square test, *P* = 0.011). Specifically, 63 loci were exceptional in both hybrid zones 1.2X more than expected, 35 were exceptional only in the central Texas hybrid zone, 1,610 were exceptional only in the *A. trifoliolata* intraspecific hybrid zone, and 1,531 were exceptional in neither.

## Discussion

### Genotypic and Phenotypic Variation Reveal Complex Evolutionary Histories

In *Alloberberis*, patterns of standing genetic and phenotypic variation revealed a mosaic of historical divergence, heretofore cryptic lineages, and localized admixture that only partially aligns with current nominal taxonomy. Across all measures of genotypic and phenotypic divergence examined, the deepest evolutionary split occurred between *A. trifoliolata* and the remaining individuals with pinnately compound leaves (Supplemental Figure 1). This comports with previous phylogenetic work by Yu & Chung (2017) and Hsieh et al. (2022) that similarly found that the deepest evolutionary divide occurred between the same trifoliolate and pinnately compound lineages.

While phenotypic variation frequently aligns with genetic variation across deep evolutionary divisions, lineages that have diverged more recently often remain morphologically similar and can confound taxonomic classification (Kool et al., 2012; Dussex et al., 2018; Struck et al., 2018; Burbrink et al., 2020; Zalmat et al., 2021; Morard et al., 2024). Consistent with this pattern, concordance among genetic structure, phenotypic variation, and nominal taxonomy in *Alloberberis* broke down across the closely related pinnately compound lineages. Specifically, collections from Arizona and Utah initially purported to be *A. fremontii* based on their iNaturalist and iDigBio collection designations (Figure 1) clustered closely with New Mexico collections that were purported to be *A. haematocarpa* in the genetic PCA (Figure 3), remained part of the same ancestry group at lower-k ENTROPY runs (Figure 4), and exhibited relatively limited pairwise genetic differentiation (G_ST_ = 0.067, Figure 5). In contrast, Arizona collections initially purported to be *A. haematocarpa* clearly separated from all other collections across PC2, formed a distinct genetic cluster by k = 4 in ENTROPY, and revealed substantially greater pairwise divergence from both purported *A. haematocarpa* from New Mexico (G_ST_ = 0.171) and all purported *A. fremontii* collections (G_ST_ = 0.175; Figure 5). Importantly, the phenotypic variation observed across these pinnately compound groups largely mirrored that of the underlying genetic structure rather than nominal species designations (Figure 6). Although there was substantial overlap across these groups in overall morphospace, purported *A. fremontii* and *A. haematocarpa* individuals from New Mexico overlapped much more extensively with each other than either did with Arizona *A. haematocarpa*, mirroring the patterns of genetic divergence. Thus, while closely related pinnately compound lineages cannot be easily distinguished in the field, multivariate leaf morphological data still align with finer-scale genomic differentiation, though much more subtly than the deep split separating them from *A. trifoliolata*.

The discordance between nominal taxonomy and underlying patterns of both genomic and phenotypic variation, particularly within collections of putative *A. haematocarpa*, likely reflects the original description of the species from an 1895 type specimen collected from the White Mountains in New Mexico (Torrey Botanical Club, 1898). Notably, a collection locale situated only ∼30 kilometers from the White Mountain Wilderness comprised putative *A. haematocarpa* individuals that clustered closely with *A. fremontii* from Utah and northern Arizona at lower k clustering solutions, separating as a distinct cluster only at k = 6 (Figure 4). Furthermore, those New Mexico *A. haematocarpa* individuals were far less differentiated from purported *A. fremontii* (G_ST_ = 0.067) than from Arizona collections purported to be *A. haematocarpa* (G_ST_ = 0.171). As a consequence, current identifications across herbarium and iNaturalist records assign separate species names to lineages exhibiting small amounts of genetic and morphometric divergence (e.g. purported *A. fremontii* and *A. haematocarpa* accessions from New Mexico), while grouping together lineages that reveal much more genetic and morphometric differentiation (e.g. purported *A. haematocarpa* accessions from Arizona and New Mexico). It is therefore apparent that current naming conventions do not align with the evolutionary relationships among these lineages, and future taxonomic or phylogenetic treatments must account for these underlying genomic and phenotypic differences.

Within nominal *A. trifoliolata*, population genetic analysis uncovered a pronounced geographic division between eastern collections in central Texas and western collections in Arizona (G_ST_ = 0.103, Figure 5), which resolved as two distinct genetic lineages at k = 7 in ENTROPY along with substantial admixture between the two lineages in West Texas (Figure 4). The geographic distribution of these ancestry components is consistent with secondary contact, as admixture between two previously differentiated lineages provides a likely explanation for the East-to-West gradation in genetic ancestry. Despite this genomic differentiation, Arizona and central Texas *A. trifoliolata* overlapped substantially in multivariate leaf morphospace (Figure 6), consistent with either morphological stasis during this genetic divergence or stabilizing selection on the leaf morphological traits in these arid habitats. A plausible hypothesis for this intraspecific genetic differentiation involves allopatric divergence driven by ancestral populations expanding northward from Mexico on opposite sides of the Sierra Madre Oriental mountain range, followed by secondary contact and extensive admixture in West Texas. This scenario is consistent with previous phylogeographic evidence indicating that *A. trifoliolata* underwent repeated range contractions, expansions, and changes in geographic connectivity associated with historical climatic fluctuations (Angulo et al., 2017).

### Variable Hybrid Zone Histories and Asymmetries in Gene Flow

Within *Alloberberis,* genetic analyses revealed hybridization across two evolutionarily distinct contact zones that fundamentally differ with respect to their hybrid class composition, spatial context, and history of contact (Figures 1 & 7). In central Texas, where *A. trifoliolata* and *A. swaseyi* co-occur along the Balcones Escarpment, hybridization is dominated by F_1_ hybrids (41 of 54 hybrid genotypes - 75.9%) alongside a small number of later generation backcross hybrids (13 of 54 - 24.1%). Although substantial prezygotic isolation in the form of divergent flowering phenologies exists between these species (Harms, 2007), such isolation is clearly incomplete, and interspecific cross-pollination occurs at times. The absence of F_2_ hybrids and scarcity of later-generation backcrosses could reflect several non-mutually exclusive processes including ecological or intrinsic selection against recombinant progeny after establishment, or low fertility that limits the production of backcrosses. Notably, extensive field observations of central Texas F_1_ hybrids indicate that very few of such individuals set seed, with many plants appearing largely sterile (N. H. Martin unpublished observations). In contrast, the newly identified intraspecific contact zone in West Texas spans a broad range of genetic intergradation between the Arizona and central Texas lineages of *A. trifoliolata*. Each admixed individual sampled from this region was found to be a later-generation recombinant, with no non-admixed parental genotypes or F_1_ hybrids detected. Unlike the central Texas *A. swaseyi × A. trifoliolata* hybrid zone where initial hybrid formation is still ongoing, this extensive hybrid swarm may reflect a longer history of secondary contact and multi-generational admixture in which recombinant genotypes have persisted across West Texas.

Both contact zones also exhibited asymmetries in cytoplasmic inheritance that decoupled initial F_1_ hybrid formation from later-generation backcrossing and nuclear introgression. In central Texas, 85.4% of F_1_ hybrids (35 of 41) had chloroplasts inherited from *A. swaseyi* and only 14.6% (6 of 41) from *A. trifoliolata*, revealing that *A. trifoliolata* predominately serves as the pollen parent during initial F_1_ hybrid formation. Because *A. trifoliolata* is consistently more abundant than *A. swaseyi* where they co-occur (Harms 2007), local pollen swamping likely drives this maternal bias, as is consistent with other flowering plant hybrid zones that have similar demographic asymmetries (Chan & Levin, 2005; Arnold et al., 2010; Keller et al., 2021; Martin et al., 2025). Additionally, because *A. trifoliolata* flowering peaks earlier than that of *A. swaseyi*, interspecific hybridization primarily occurs between *A. trifoliolata* flowers that open late in their flowering season and early opening flowers of *A. swaseyi* (Harms, 2007). Early-opening flowers often exhibit a significantly higher fruit set than those that are produced later (Stephenson, 1981; Brunet & Charlesworth, 1995; Diggle, 1995; Hove et al., 2016; Valdés & Ehrlén, 2024), potentially biasing even further the F_1_ hybrid formation towards *A. swaseyi* as the maternal parent. Despite this strong maternal F_1_ bias, subsequent backcrossing was heavily skewed in the opposite direction towards *A. trifoliolata* (11 of 13 backcrosses, compared with only two backcrosses toward *A. swaseyi*). Of the 11 individuals backcrossed toward *A. trifoliolata*, nine (81.8%) retained *A. swaseyi* chloroplasts and two (18.2%) carried those derived from *A. trifoliolata*, whereas both individuals backcrossed towards *A. swaseyi* carried *A. swaseyi* chloroplasts. Thus, the direction of initial F_1_ formation does not dictate the direction of subsequent introgression, and the scarcity of backcrossing toward *A. swaseyi* may limit the extent to which this rare endemic is genetically swamped by *A. trifoliolata*.

In the intraspecific *A. trifoliolata* hybrid zone, all 67 hybrid individuals analyzed carried Arizona chloroplast haplotypes regardless of the nuclear genomic ancestry (Figure 7b). A likely explanation for this cyto-nuclear pattern is East-to-West pollen flow following post-glacial secondary contact (Petit et al., 2004; Angulo et al., 2017). Across the elevational and climatic gradient spanning central Texas to Arizona, lower-elevation eastern populations may initiate flowering earlier in the spring than those of higher-elevation western populations, consistent with documented elevational differences in flowering phenology (Matter et al., 2013). This is potentially creating a directional phenological wave in which eastern pollen fertilizes western ovules. Over multiple generations of this westward pollen-mediated gene flow, local western chloroplasts have likely remained in place while eastern nuclear alleles are introgressing westward. Alternatively, selection favoring Arizona chloroplast haplotypes or particular cytonuclear interactions may have contributed to the persistence of Arizona cytoplasmic ancestry across this hybrid zone.

### Extreme Historical Divergence Associates with Exceptional Genomic Ancestry in Contemporary Hybrid Zones

Locus-specific patterns of ancestry differed substantially between the two hybrid zones in both the number and proportion of genomic cline outliers. In the Central Texas *A. swaseyi × A. trifoliolata* hybrid zone, only 288 of 33,340 loci (0.86%) exhibited significant shifts in cline centers (*α*), and no loci exhibited significant shifts in cline slope (*β*). In contrast, in the West Texas intraspecific *A. trifoliolata* hybrid zone, 7,354 of 37,992 loci (19.4%) deviated significantly for *α* and 5,219 loci (13.7%) deviated significantly for *β*. These differing distributions in *α* and *β* across the two hybrid zones could potentially reflect differences in parental divergence, demographic history, recombination rates, the time since initial contact, or selective pressures. However, it should be noted that there is likely a major disparity in statistical power to detect outlier *α* and *β* loci between the two datasets. Because F_1_ hybrids have not undergone recombination between divergent parental genomes and therefore provide limited information about locus-specific ancestry patterns following recombination, we excluded F_1_ individuals from BGC analyses to focus specifically on recombinant hybrid genomes. Consequently, although 54 hybrids were sampled in the Central Texas hybrid zone, only 13 recombinant hybrid genotypes were used for BGC analysis after the 41 F_1_ hybrids were removed from the dataset (compared with the 67 late-generation hybrids used in the *A. trifoliolata* intraspecific hybrid zone from west Texas). Therefore, the far greater number of exceptional loci observed in the intraspecific hybrid zone could not only reflect any number of underlying evolutionary processes, but also simply the statistical power to detect significant deviations in *α* and *β*.

Across both hybrid zones, loci with extreme differentiation (upper 1% G_ST_) between the non-admixed parental populations were also significantly overrepresented among the BGC *α* and *β* outliers detected (2.4 × more than expected for Central Texas *A. swaseyi* × *A. trifoliolata*, and 1.15 × more than expected for West Texas *A. trifoliolata* × *A. trifoliolata*). Locus-specific G_ST_ quantifies historical divergence that has accumulated across non-admixed parental lineages prior to secondary contact, whereas BGC *α* and *β* parameters estimate departures from neutral introgression in populations undergoing much more recent hybridization. *Alloberberis trifoliolata* and *A. swaseyi* exhibit deep genome-wide divergence (G_ST_ = 0.693; Figure 5), and contemporary hybridization between the two taxa in Central Texas is largely dominated by F_1_ progeny. Conversely, the non-admixed parental populations of the West Texas *A. trifoliolata* contact zone exhibit much shallower genome-wide divergence (G_ST_ = 0.103), with the hybrid swarm comprising late-generation recombinants devoid of F_1_ progeny. Even across these contrasting evolutionary histories, consisting of both shallow and deep parental divergence prior to secondary contact as well as multi-generational versus recent hybridization, the most differentiated loci were disproportionately found to also exhibit significant excess ancestry or deviant cline slopes. While any number of deterministic or stochastic evolutionary forces, including both selection and random genetic drift, may result in a locus being identified as an outlier for G_ST_, *α* or *β*, testing for associations between historical locus-specific divergence and genomic cline outliers is widely used to infer that selection has operated (Gompert & Buerkle, 2011; Gompert et al., 2012; Harrison & Larson, 2016; Sung et al. 2018). Furthermore, finding these statistically significant associations in not one, but two separate contact zones provides independent and compelling support that loci under historical selection are also under selection in different *Alloberberis* hybrid zones (Kingston et al., 2017; Chaturvedi et al. 2020; Westram et al., 2021; Blain et al. 2025).

### Genomic Cline Outlier Loci Overlap Across Independent Hybrid Zones

Comparing independent hybrid zones that differ with respect to evolutionary, ecological, and geographic contexts provides a powerful framework for testing whether selection acts in a repeatable and deterministic fashion rather than stochastically at a more local scale (Mandeville et al., 2017; Chaturvedi et al., 2020; Langdon et al., 2022). The Central Texas *A. swaseyi* × *A. trifoliolata* contact zone involves localized, early-generation (F_1_-dominated) hybridization between long-diverged species along the Balcones Escarpment, whereas the West Texas *A. trifoliolata* contact zone consists of a geographically broad distribution of late-generation recombinants between much less diverged lineages. Despite these stark differences in parental divergence, hybrid class structure, and spatial / ecological scale, homologous loci were revealed to be genomic cline outliers across these contrasting hybrid zones significantly more frequently than expected by chance (63 of 3,239 shared loci, 1.2 × expected, P = 0.011). This nonrandom overlap may indicate that selection acts repeatedly on the same genomic regions across distinct evolutionary, ecological, and geographic contexts, which may reflect parallel ecological selection on conserved functional loci, intrinsic genetic incompatibilities, shared recombination landscapes, or physical linkage (Nosil et al., 2009, Cutter & Payseur, 2013; Gompert et al., 2014a). Shared outlier status does not require that the same evolutionary forces are responsible for exceptional ancestry at these loci, nor whether the direction or magnitude of ancestry deviation is consistent between hybrid zones as local environmental and geographic differences may alter how selection acts on individual loci (Taylor et al., 2015; Bolte et al., 2024). Thus, the repeated occurrence of overlapping sets of genomic cline outliers suggests that selection acts predictably on shared genomic targets across distinctly different hybrid zones.

Altogether, patterns of genomic and phenotypic variation within *Alloberberis* reveal that current taxonomic designations do not fully capture the extent of evolutionary divergence among lineages. Hybridization between lineages with substantially different levels of parental divergence generated contrasting patterns of hybrid class composition, cytoplasmic inheritance, and nuclear genetic exchange. Despite these differences, similarities emerged in the genomic consequences of hybridization at the locus-specific level. In both hybrid zones, genomic regions exhibiting exceptional differentiation between parental lineages disproportionately exhibited exceptional patterns of ancestry following hybridization. Furthermore, the repeated occurrence of exceptional ancestry at homologous loci suggests that the genomic consequences of hybridization are not entirely contingent upon the evolutionary circumstances under which lineages come into contact. Together, these observations suggest that patterns of divergence accumulated throughout the evolutionary histories of parental lineages may provide a foundation for predicting the genomic consequences of subsequent hybridization. Despite the complexity of evolutionary processes contributing to divergence and genetic exchange, some genomic consequences of hybridization may therefore be evolutionarily predictable and repeatable.

## Acknowledgements

We thank the Texas EcoLab program for funding this research, along with Morris White, Austin Holt, and Laylon Mokry for their help with data collection. Also, Ali Khan, Ingrid Leake, Quinn Maedgen, Mercedez Moreno-Gomez, Bethany Pomaski, Madelyn Stone, Kassy Solis, and Madelyn Whitley for their invaluable help with measuring phenotypes. We would also like to thank the Borstein-Fuess-Martin-Nice-Ott lab group for all their help in bringing this project together and all their valuable feedback.

## Author Contributions

BSE and NHM conceived the idea. BSE, ASZ, and AM collected the data. BSE and AM analyzed the data. BSE, ASZ, and NHM contributed equally to the writing and reviewing of the manuscript.

## Data Availability

All of the files used to generate our analyses can be found at https://doi.org/10.5061/dryad.djh9w0wfg

