## Supplementary material for "Population Structure, Hybridization, and Repeatable Patterns of Exceptional Hybrid Ancestry Across North American *Alloberberis* Lineages": Supplemental.docx

**Supplemental Figures and Tables**

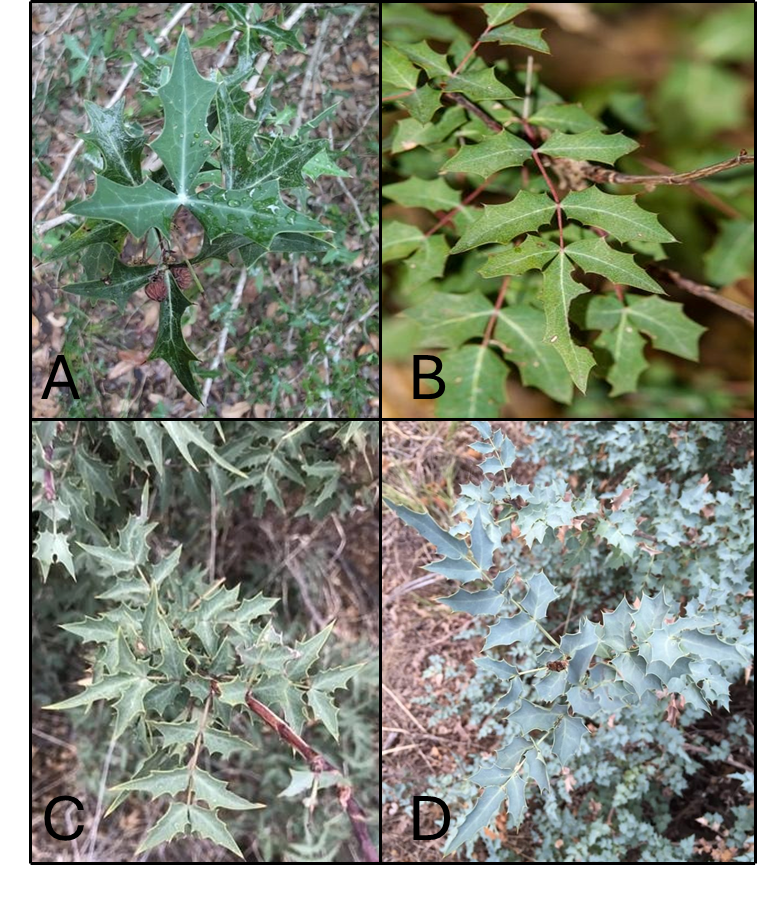

**Supplemental Figure 1:** Photos of each of the respective taxa sampled in this study. **(A)** *A. trifoliolata* with trifoliate and palmately compound leaf morphology (photo courtesy of co-author).  **(B)** *A. swaseyi* leaf morphology, showing pinnately compound leaves with leaflet counts ranging from 2-7 **(**photo courtesy of Inaturalist)**. (C)** *A. haematocarpa* leaf morphology showing opposite, pinnately-compounded leaflets with a lance-like terminal leaflet substantially longer than surrounding leaflets (photo by Inaturalist user mfperarson). **(D)** *A. fremontii* leaf morphology showing pinnately compound leaflets with a more oval-like terminal leaf (photo courtesy of Inaturalist).

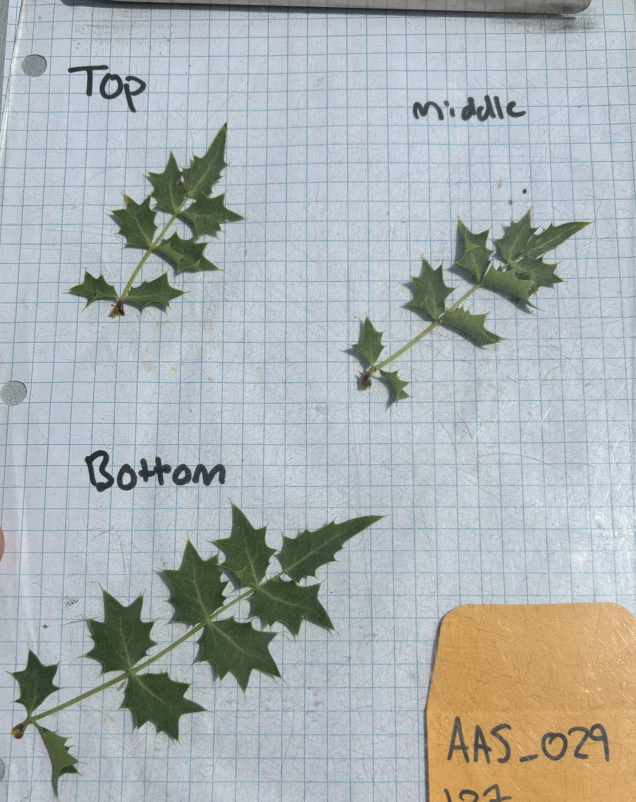

**Supplemental Figure 2:** An image showing the differences in size and shape of leaves from the same plant.

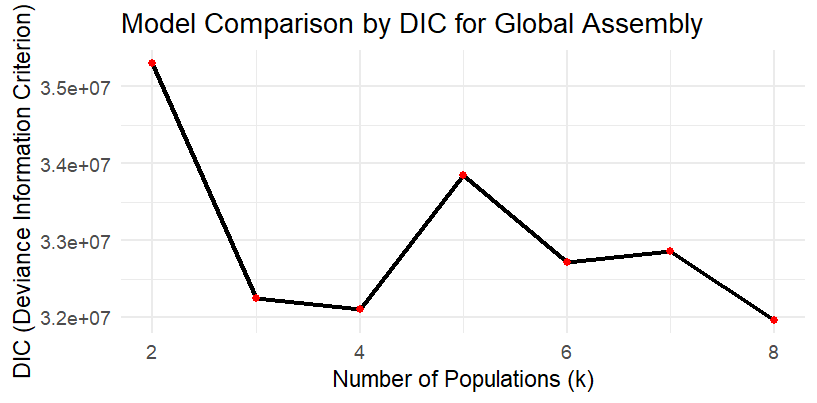

**Supplemental Figure 3**: DIC plotted by each k from the global ENTROPY output. Points for k 9 and 10 were excluded as their DIC increased so greatly that it skewed the graph where no distinguishable changes can be seen between k’s.

**Supplemental Table 4**: The global ENTROPY model statistics

| **k** | **Median ESS** | **Gelman Rubin** | **Model Deviance** | **Effective Parameters** | **DIC** |
| --- | --- | --- | --- | --- | --- |
| 2 | 2638.803764 | 1.00 | 25999561 | 9311468 | 35311029 |
| 3 | 2556.037497 | 1.00 | 23495122 | 8747187 | 32242309 |
| 4 | 2692.202728 | 0.999 | 21924160 | 10175336 | 32099496 |
| 5 | 1310.479263 | 1.04 | 21814447 | 12027372 | 38841819 |
| 6 | 1582.645224 | 1.00 | 23176924 | 11333016 | 32709940 |
| 7 | 1519.628072 | 1.00 | 20608994 | 11247556 | 32856550 |
| 8 | 1411.205 | 1.03 | 20609223 | 11354458 | 31963681 |
| 9 | 1356.453 | 1.19 | 18417682 | 38012915817 | 38031333500 |
| 10 | 2005.611 | 5.26 | 17955531 | 19284625951 | 19302581482 |

**Supplemental Table 5:** A table of the model statistics from the Bayesian Genomic Clines analysis across four chains from our central Texas hybrid zone.

| **Parameter** | **Gelman Rubin** | **Median ESS** |
| --- | --- | --- |
| Alpha | 1.000 | 653.3 |
| Beta | 1.039 | 3782 |
| Hybrid Index | 1.002 | 12 |

**Supplemental Table 6:** A table of the model statistics from the Bayesian Genomic Clines analysis across four chains from within the *A. trifoliolata* hybrid zone.

| **Parameter** | **Gelman Rubin** | **Median ESS** |
| --- | --- | --- |
| Alpha | 1.026 | 83.2 |
| Beta | 1.105 | 10.85 |
| Hybrid Index | 1.005 | 6.59 |

**Supplemental Table 7**: Table showing the possible parental donor of chloroplast DNA in the Central Texas hybrid zone between *A. trifoliolata* and *A. swaseyi*. Individuals who have an * and are bolded are backcrossed hybrids confirmed by ENTROPY see figure 7.

| Individuals | Mean allele frequency distance from *A.* *trifoliolata* | Mean allele frequency distance from *A. swaseyi* | Assigned maternal parent |
| --- | --- | --- | --- |
| abi_001 | 0.98291 | 0 | *swaseyi* |
| abi_014 | 0.98291 | 0 | *swaseyi* |
| abi_015 | 0.98291 | 0 | *swaseyi* |
| abi_018 | 0.98291 | 0 | *swaseyi* |
| abi_022 | 0.98291 | 0 | *swaseyi* |
| abi_024 | 0.98291 | 0 | *swaseyi* |
| abi_033 | 0.01709 | 1 | *trifoliolata* |
| abi_034 | 0.01709 | 1 | *trifoliolata* |
| abi_036 | 0.01709 | 1 | *trifoliolata* |
| **abi_042*** | 0.98291 | 0 | *swaseyi* |
| abi_044 | 0.98291 | 0 | *swaseyi* |
| abi_046 | 0.98291 | 0 | *swaseyi* |
| **abi_128*** | 0.98291 | 0 | *swaseyi* |
| abi_131 | 0.98291 | 0 | *swaseyi* |
| abi_132 | 0.98291 | 0 | *swaseyi* |
| abi_133 | 0.98291 | 0 | *swaseyi* |
| abi_148 | 0.98291 | 0 | *swaseyi* |
| abi_151 | 0.98291 | 0 | *swaseyi* |
| abi_152 | 0.98291 | 0 | *swaseyi* |
| **abi_161*** | 0.98291 | 0 | *swaseyi* |
| abi_179 | 0.01709 | 1 | *trifoliolata* |
| abi_185 | 0.98291 | 0 | *swaseyi* |
| abi_205 | 0.98291 | 0 | *swaseyi* |
| **abi_207*** | 0.98291 | 0 | *swaseyi* |
| **abi_208*** | 0.98291 | 0 | *swaseyi* |
| abi_212 | 0.98291 | 0 | *swaseyi* |
| abi_213 | 0.98291 | 0 | *swaseyi* |
| abi_217 | 0.98291 | 0 | *swaseyi* |
| abi_219 | 0.98291 | 0 | *swaseyi* |
| abi_222 | 0.98291 | 0 | *swaseyi* |
| abi_225 | 0.98291 | 0 | *swaseyi* |
| abi_229 | 0.98291 | 0 | *swaseyi* |
| abi_242 | 0.01709 | 1 | *trifoliolata* |
| abi_246 | 0.98291 | 0 | *swaseyi* |
| abi_248 | 0.98291 | 0 | *swaseyi* |
| abi_251 | 0.98291 | 0 | *swaseyi* |
| abi_253 | 0.01709 | 1 | *trifoliolata* |
| abi_258 | 0.98291 | 0 | *swaseyi* |
| **abi_282*** | 0.98291 | 0 | *swaseyi* |
| **abi_309*** | 0.98291 | 0 | *swaseyi* |
| abi_324 | 0.98291 | 0 | *swaseyi* |
| abi_327 | 0.98291 | 0 | *swaseyi* |
| abi_330 | 0.98291 | 0 | *swaseyi* |
| **abi_338*** | 0.98291 | 0 | *swaseyi* |
| **abi_339*** | 0.98291 | 0 | *swaseyi* |
| **abi_343*** | 0.98291 | 0 | *swaseyi* |
| **abi_344*** | 0.98291 | 0 | *swaseyi* |
| abi_345 | 0.98291 | 0 | *swaseyi* |
| abt_067 | 0.98291 | 0 | *swaseyi* |
| **abt_190*** | 0.01709 | 1 | *trifoliolata* |
| hah_001 | 0.98291 | 0 | *swaseyi* |
| hah_002 | 0.98291 | 0 | *swaseyi* |
| **hat_013*** | 0.01709 | 1 | *trifoliolata* |
| tah_001 | 0.98291 | 0 | *swaseyi* |

**Supplemental Table 8:** Table showing the possible parental donor of chloroplast DNA in the hybrid zone between *A. trifoliolata* collected for Arizona and *A. trifoliolata* from Central Texas

| Individuals | Mean allele frequency distance from Arizona *A.* *trifoliolata* | Mean allele frequency distance from Central Texas *A.* *trifoliolata* | Assigned maternal parent |
| --- | --- | --- | --- |
| bat_001 | 0.99809 | 0.00191 | *Arizona A. trifoliolata* |
| bat_005 | 0.99809 | 0.00191 | *Arizona A. trifoliolata* |
| eat_001 | 0.99809 | 0.00191 | *Arizona A. trifoliolata* |
| eat_003 | 0.99809 | 0.00191 | *Arizona A. trifoliolata* |
| eat_004 | 0.99809 | 0.00191 | *Arizona A. trifoliolata* |
| gat_003 | 0.99809 | 0.00191 | *Arizona A. trifoliolata* |
| gat_006 | 0.99809 | 0.00191 | *Arizona A. trifoliolata* |
| gat_007 | 0.99809 | 0.00191 | *Arizona A. trifoliolata* |
| gat_008 | 0.99809 | 0.00191 | *Arizona A. trifoliolata* |
| gat_009 | 0.99809 | 0.00191 | *Arizona A. trifoliolata* |
| gat_010 | 0.99809 | 0.00191 | *Arizona A. trifoliolata* |
| gat_011 | 0.99809 | 0.00191 | *Arizona A. trifoliolata* |
| gat_013 | 0.99809 | 0.00191 | *Arizona A. trifoliolata* |
| gat_014 | 0.99809 | 0.00191 | *Arizona A. trifoliolata* |
| gat_015 | 0.99809 | 0.00191 | *Arizona A. trifoliolata* |
| gat_016 | 0.99809 | 0.00191 | *Arizona A. trifoliolata* |
| gat_017 | 0.99809 | 0.00191 | *Arizona A. trifoliolata* |
| gat_018 | 0.99809 | 0.00191 | *Arizona A. trifoliolata* |
| gat_020 | 0.99809 | 0.00191 | *Arizona A. trifoliolata* |
| gat_021 | 0.99809 | 0.00191 | *Arizona A. trifoliolata* |
| gat_022 | 0.99809 | 0.00191 | *Arizona A. trifoliolata* |
| gat_023 | 0.99809 | 0.00191 | *Arizona A. trifoliolata* |
| gat_024 | 0.99809 | 0.00191 | *Arizona A. trifoliolata* |
| gat_025 | 0.99809 | 0.00191 | *Arizona A. trifoliolata* |
| gat_027 | 0.99809 | 0.00191 | *Arizona A. trifoliolata* |
| gat_029 | 0.99809 | 0.00191 | *Arizona A. trifoliolata* |
| gat_030 | 0.99809 | 0.00191 | *Arizona A. trifoliolata* |
| gat_031 | 0.99809 | 0.00191 | *Arizona A. trifoliolata* |
| jat_001 | 0.99809 | 0.00191 | *Arizona A. trifoliolata* |
| jat_002 | 0.99809 | 0.00191 | *Arizona A. trifoliolata* |
| jat_003 | 0.99809 | 0.00191 | *Arizona A. trifoliolata* |
| jat_004 | 0.99809 | 0.00191 | *Arizona A. trifoliolata* |
| jat_005 | 0.99809 | 0.00191 | *Arizona A. trifoliolata* |
| kat_001 | 0.99809 | 0.00191 | *Arizona A. trifoliolata* |
| kat_005 | 0.99809 | 0.00191 | *Arizona A. trifoliolata* |
| kat_006 | 0.99809 | 0.00191 | *Arizona A. trifoliolata* |
| kat_007 | 0.99809 | 0.00191 | *Arizona A. trifoliolata* |
| kat_008 | 0.99809 | 0.00191 | *Arizona A. trifoliolata* |
| kat_009 | 0.99809 | 0.00191 | *Arizona A. trifoliolata* |
| kat_010 | 0.99809 | 0.00191 | *Arizona A. trifoliolata* |
| kat_011 | 0.99809 | 0.00191 | *Arizona A. trifoliolata* |
| kat_012 | 0.99809 | 0.00191 | *Arizona A. trifoliolata* |
| kat_013 | 0.99809 | 0.00191 | *Arizona A. trifoliolata* |
| kat_014 | 0.99809 | 0.00191 | *Arizona A. trifoliolata* |
| kat_015 | 0.99809 | 0.00191 | *Arizona A. trifoliolata* |
| kat_018 | 0.99809 | 0.00191 | *Arizona A. trifoliolata* |
| kat_020 | 0.99809 | 0.00191 | *Arizona A. trifoliolata* |
| lat_001 | 0.99809 | 0.00191 | *Arizona A. trifoliolata* |
| lat_003 | 0.99809 | 0.00191 | *Arizona A. trifoliolata* |
| lat_004 | 0.99809 | 0.00191 | *Arizona A. trifoliolata* |
| lat_005 | 0.99809 | 0.00191 | *Arizona A. trifoliolata* |
| lat_006 | 0.99809 | 0.00191 | *Arizona A. trifoliolata* |
| vat_001 | 0.99809 | 0.00191 | *Arizona A. trifoliolata* |
| vat_002 | 0.99809 | 0.00191 | *Arizona A. trifoliolata* |
| vat_004 | 0.99809 | 0.00191 | *Arizona A. trifoliolata* |
| vat_006 | 0.99809 | 0.00191 | *Arizona A. trifoliolata* |
| vat_009 | 0.99809 | 0.00191 | *Arizona A. trifoliolata* |
| vat_010 | 0.99809 | 0.00191 | *Arizona A. trifoliolata* |
| vat_015 | 0.99809 | 0.00191 | *Arizona A. trifoliolata* |
| vat_016 | 0.99809 | 0.00191 | *Arizona A. trifoliolata* |
| vat_019 | 0.99809 | 0.00191 | *Arizona A. trifoliolata* |
| vat_022 | 0.99809 | 0.00191 | *Arizona A. trifoliolata* |
| vat_025 | 0.99809 | 0.00191 | *Arizona A. trifoliolata* |
| vat_026 | 0.99809 | 0.00191 | *Arizona A. trifoliolata* |
| vat_027 | 0.99809 | 0.00191 | *Arizona A. trifoliolata* |
| vat_028 | 0.99809 | 0.00191 | *Arizona A. trifoliolata* |
| vat_030 | 0.99809 | 0.00191 | *Arizona A. trifoliolata* |
